# Enhancing High-Dimensional Medical Image Classification via Hybrid Neural Quantum Embedding and Tensor Network Acceleration

**DOI:** 10.64898/2026.12.17.774947

**Authors:** Aninda Astuti, Pin-Keng Shih, Kuan-Tsae Huang, Jeffrey J.P. Tsai, Ka-Lok Ng

## Abstract

Accurate medical image classification remains challenging when training datasets are limited and feature spaces are high-dimensional. Under such conditions, both classical and quantum models may suffer from overfitting and unstable generalization. Quantum machine learning provides an alternative framework for feature representation and classification; however, its practical application remains constrained by computational cost and inconsistent predictive performance. In this study, we investigate the effectiveness of Neural Quantum Embedding (NQE) and tensor-network-accelerated quantum kernel methods for medical image classification.

Four classification pipelines were evaluated on four MedMNIST datasets, namely DermaMNIST, PneumoniaMNIST, RetinaMNIST, and TissueMNIST: BSP+QSVC, NQE+SVC, NQE+BSP+QSVC, and NQE+BSP+TN+QSVC. Principal component analysis was employed to reduce image dimensionality, and experiments were performed using representations based on six and eight principal components. NQE was used to learn task-specific feature transformations, while NVIDIA cuTensorNet was employed to accelerate quantum-kernel evaluation through tensor-network contraction.

The results indicate that incorporating Neural Quantum Embedding (NQE) generally improved classification performance over the BSP+QSVC baseline across the evaluated datasets. Notably, under the six-PC setting, NQE+SVC achieved the highest MCC values across all four datasets. Under the eight-PC setting, NQE+BSP+TN+QSVC achieved higher MCC values in three of the four datasets, suggesting that quantum-kernel methods may benefit from richer feature representations.

Moreover, tensor-network simulation substantially reduced quantum-kernel computation time, with speed-up factors ranging from approximately 25× to 54× across datasets. These findings demonstrate that NQE enhances feature representation quality, while tensor-network contraction provides an effective strategy for accelerating simulated quantum-kernel evaluation.

## 1. Introduction: Medical Image Classification and Its Challenges

Medical image classification plays a fundamental role in computer-aided diagnosis (CAD) systems, enabling automated disease detection, prognosis, and treatment planning [1], [2]. Deep learning has already demonstrated clinically relevant image-classification performance in areas such as dermatology and broader medical decision support [3], [4]. With the rapid development of imaging technologies such as magnetic resonance imaging (MRI), computed tomography (CT), and digital pathology, the volume and complexity of biomedical imaging data have increased significantly [5]. However, the availability of labeled datasets remains constrained by patient privacy, high annotation costs, and the need for domain expertise in clinical labeling [6] [7, 8]. Active-learning and domain-knowledge approaches have therefore been investigated to reduce the labeling burden [9], [10], while standardized resources such as MedMNIST provide lightweight biomedical-imaging benchmarks [11].

This results in a persistent challenge in medical machine learning: the small-sample-size, high-dimensional-data problem [1], [12]. Medical-image feature spaces may contain hundreds to millions of pixel-level or extracted features, while the number of training samples remains comparatively small. Under these conditions, model comparison and validation can become unstable [13], [14], and the imbalance between dimensionality and sample size can lead to overfitting and poor generalization [6], [9].

Although deep learning methods such as convolutional neural networks (CNNs) have achieved remarkable success in computer vision and medical-image analysis [1], [2], their performance is often limited when training data are scarce. Full training or fine-tuning still requires carefully prepared annotated data and substantial computational resources [7], [8]. Data augmentation can partially mitigate limited sample availability, but it does not eliminate the need for robust validation and representative data [15]. As a result, developing alternative learning frameworks that can operate effectively under limited-data and high-dimensional conditions remains an important research direction.

### 1.1 Quantum Machine Learning for High-Dimensional Data

Quantum Machine Learning (QML) integrates quantum-computing principles with classical machine-learning techniques [16], [17]. By exploiting quantum-state representations, QML models operate in high-dimensional Hilbert spaces that may offer useful inductive biases for feature representation and classification [18], [19]. Among QML approaches, quantum kernel methods, particularly the Quantum Support Vector Classifier (QSVC), have gained significant attention [20]. QSVC extends classical support vector machines by replacing classical kernels with quantum kernels constructed from parameterized feature maps [21]. These maps embed classical observations into quantum states, and their expressivity and learning capacity have been examined theoretically and experimentally [22][23, 24]. Early biomedical studies and reviews suggest potential applications in disease classification, biomarker discovery, and clinical decision support [25][26–28].

Despite these potential advantages, QSVC faces several practical challenges. Its performance depends strongly on the inductive bias and design of the quantum feature map [24], [29], [30]. Fixed encoding strategies, including the ZZ feature map introduced by Havlíček et al.[21], may not adapt well to heterogeneous biomedical data; trainable quantum embeddings provide one possible alternative [31]. Optimization can also be affected by stochastic training behavior and barren plateaus [32], [33], while hardware noise may further suppress useful gradients [34], [35].

Circuit expressibility and entangling capability therefore need to be balanced against trainability [36]. In addition, repeated quantum-kernel evaluation and classical simulation become increasingly expensive as the number of samples and qubits grows [37], [38]. Although carefully designed experiments can demonstrate quantum learning advantages[39], practical scalability remains an open concern.

### 1.2 Neural Quantum Embedding and Tensor-Network Acceleration

To address these limitations, hybrid quantum-classical strategies combine trainable classical models with quantum feature maps [17], [31]. Neural Quantum Embedding (NQE) uses a classical neural network to learn a task-specific transformation before quantum encoding [40]. The goal is to improve separability in the quantum feature space while adapting the representation to the training data [24], [25].

Computational efficiency remains a critical bottleneck in QML. Conventional state-vector simulation requires resources that grow exponentially with the number of qubits [19], [41], [42]. Tensor networks instead provide structured representations of many-body quantum states [43][44–46]. When circuit topology and entanglement permit efficient contraction, optimized contraction paths and low-rank representations can substantially reduce the simulation workload [47–50]. The present implementation uses NVIDIA cuTensorNet to perform these contractions on GPUs [51].

### 1.3 Previous Work and Research Progression

In our previous study [52], we investigated hybrid quantum-classical machine learning models for gene-expression-based biomarker identification in clear cell renal cell carcinoma metastasis. Inspired by the NQE framework, we developed a classification strategy and demonstrated that integrating quantum-enhanced learning with classical preprocessing improves classification performance across three biomedical datasets. This work highlighted the potential of QML for structured biomedical data analysis and biomarker discovery.

Building upon this direction, in our second study [53], we further addressed key limitations of QSVC, particularly in terms of classification accuracy and computational efficiency. By integrating NQE with tensor-network-based quantum circuit simulation, we proposed a framework that enhances feature representation learning while significantly reducing the computational cost of quantum kernel evaluation. Our previous studies demonstrated that NQE-enhanced quantum classifiers (QSVC/QNN) achieved superior predictive performance compared with their NQE-enhanced classical counterparts (SVC/NN) across diverse biomedical datasets.

Despite these advances, both studies were primarily evaluated on structured biomedical datasets, such as gene-expression profiles. Consequently, their applicability to high-dimensional medical imaging data remains insufficiently explored. In contrast to structured tabular data, medical images exhibit complex spatial dependencies, higher dimensionality, and more intricate feature correlations, which may significantly affect the performance and scalability of QML models.

### 1.4 Research Gap and Motivation

Motivated by these limitations, a key research question remains open: whether the advantages of NQE and tensor-network-accelerated QSVC can be effectively transferred from structured biomedical data to medical image classification tasks.

Addressing this question is important for advancing QML toward practical healthcare applications [25]. Existing studies illustrate both the promise and the early-stage nature of quantum learning for chemistry, oncology, and cancer-related decision support [26–28]. Medical imaging represents a particularly challenging domain because classification performance and computational efficiency must be considered simultaneously. This motivates a systematic evaluation under high-dimensional and small image sample sizes.

### 1.5 Contributions of This Work

To address this gap, this study extends our previous NQE and tensor-network-accelerated QSVC frameworks to medical image classification. The proposed approach consists of a two-stage hybrid quantum-classical framework. In the first stage, NQE is employed to learn discriminative feature representations through a trainable classical neural network prior to quantum encoding, thereby improving separability in the quantum feature space. In the second stage, tensor-network-based quantum simulation is utilized to accelerate quantum kernel computation through efficient tensor contraction methods, enabling scalable evaluation on high-dimensional medical imaging data.

The contributions of this work are summarized as follows:

1. This study extends previous biomarker classification and QSVC optimization frameworks to the domain of medical image classification.
2. The effectiveness of the NQE-based approaches is systematically evaluated on medical imaging datasets characterized by high feature dimensionality and small sample sizes.
3. Tensor-network-based quantum simulation is integrated to improve the computational efficiency and scalability of quantum kernel evaluation.
4. A comprehensive analysis is provided on the trade-off between classification performance and computational cost in quantum-enhanced medical image analysis.

## 2. Materials and Methods

This study proposes a quantum-enhanced classification framework for medical image analysis using the MedMNIST benchmark [11]. The framework compares combinations of classical preprocessing, NQE, quantum kernel-based classification, and tensor-network optimization. Figure 1 presents the overall workflow, showing how the input medical images are transformed and classified through four experimental frameworks. The workflow begins with image resizing and normalization. Because the images contain high-dimensional pixel information, principal component analysis (PCA) is used to reduce feature dimensionality before quantum encoding [54]. The number of qubits is then determined by the number of retained PCA components: an input vector with n retained features is encoded using an n-qubit circuit, with one feature mapped to each qubit.

**Figure 1.**
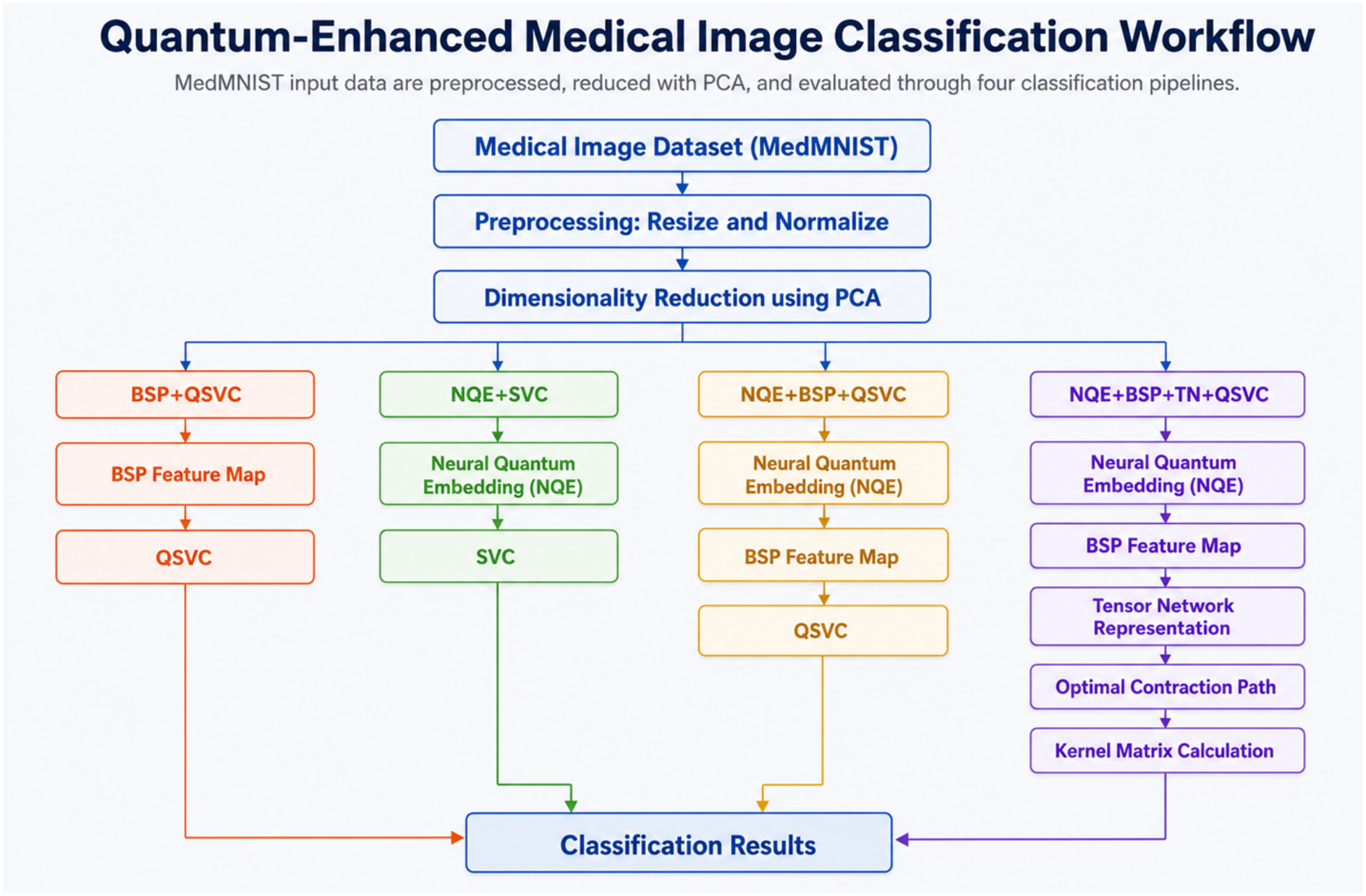
Overall workflow of the proposed quantum-enhanced medical-image classification framework using the MedMNIST datasets. The workflow includes preprocessing, PCA dimensionality reduction, NQE-based transformation, BSP quantum feature encoding, tensor-network acceleration, and classification.

Four classification frameworks are evaluated: BSP+QSVC, NQE+SVC, NQE+BSP+QSVC, and NQE+BSP+TN+QSVC. Here, BSP (Basic State Preparation) refers to a quantum feature-encoding layer composed of the Hadamard, Ry, Rz and CX entangling operations. This layer maps computational basis states into trainable quantum feature representations, enabling the extraction of informative quantum features before the application of entangling operations. NQE+BSP+TN+QSVC implements the same BSP-based QSVC classifier as NQE+BSP+QSVC, with tensor networks used only to accelerate quantum-kernel evaluation rather than modification of the underlying classifier. The shallow circuit depth and local connectivity of the BSP feature map make tensor-network contraction particularly efficient.

The first framework employs a BSP-based feature map followed by QSVC. The second integrates NQE with a classical SVC. The third combines NQE and a BSP feature map with QSVC-based classification. The fourth further extends this framework by incorporating tensor-network representations and optimal contraction path selection prior to QSVC classification.

### 2.1 Input Data and Dimensionality Reduction

In this study, four medical image datasets were selected from the publicly available MedMNIST database (https://medmnist.com) to evaluate the proposed QSVC framework [11].

#### DermaMNIST Dataset

The DermaMNIST dataset consists of dermoscopic skin lesion images represented as two-dimensional color images. Each image has dimensions of 28 × 28 × 3 pixels and is flattened into a feature vector containing 2,352 features. In this work, a binary classification task was constructed using two classes: Class 0 (actinic keratoses and intraepithelial carcinoma) and Class 1 (basal cell carcinoma). The training set contains 228 samples from Class 0 and 359 samples from Class 1, while the testing set contains 66 samples from Class 0 and 103 samples from Class 1.

#### PneumoniaMNIST Dataset

The PneumoniaMNIST dataset consists of chest X-ray images represented as two-dimensional grayscale images. Each image has dimensions of 28 × 28 pixels and is represented by a feature vector containing 784 features. The original training set contains 1,214 samples from Class 0 and 3,494 samples from Class 1. To address class imbalance while reducing computational cost, the majority class was downsampled to create a balanced training dataset consisting of 350 samples per class. The testing set contains 234 samples from Class 0 and 390 samples from Class 1.

#### RetinaMNIST Dataset

The RetinaMNIST dataset contains retinal fundus images represented as two-dimensional color images. Each image has dimensions of 28 × 28 × 3 pixels and is converted into a feature vector containing 2,352 features. To alleviate the effects of class imbalance and limit computational overhead, a balanced training set was generated by downsampling the data such that each class contained 128 samples, while the testing set contained 174 samples from Class 0 and 46 samples from Class 1.

#### TissueMNIST Dataset

The TissueMNIST dataset consists of histopathological tissue images represented as two-dimensional grayscale images. Each image has dimensions of 28 × 28 pixels and is represented by a 784-dimensional feature vector. A balanced subset containing 300 samples from each class was selected for training. The testing set contains 300 samples from Class 0 and 300 samples from Class 1.

**Table 1.** Summary of the four datasets and the numbers of class 0 and class 1 samples in the training and testing sets. An asterisk (*) denotes a balanced experimental training subset selected using a predefined random seed.

|  | Experimental Training class (0 / 1) | Experimental Testing class (0 / 1) | Original Training class (0 / 1) | Original Testing class (0 / 1) |
|---|---|---|---|---|
| DermaMNIST | 228 / 359 | 66 / 103 | 228 / 359 | 66 / 103 |
| PneumoniaMNIST | 350 / 350 * | 234 / 390 | 1214/3494 | 234/390 |
| RetinaMNIST | 128 / 128 * | 174 / 46 | 486/128 | 174/46 |
| TissueMNIST | 300 / 300 * | 300 / 300 | 53075/7814 | 15165/2233 |

### 2.2 Quantum Circuit Design

In this study, two quantum circuit designs are used to encode the PCA-reduced medical image features into quantum states. The first circuit is the ZZ feature map, which is used in the NQE part. The second circuit is the BSP feature map, which is used for tensor-network representation and quantum support vector classification. Both circuits transform classical input features into a higher-dimensional quantum feature space, but they differ in their gate structure and the way they introduce feature interactions between qubits. The circuit examples in Figures 2 and 3 use six qubits because six PCs are selected as input features. However, the qubit number can be adjusted depending on the number of features used in the experiment.

**Figure 2.**
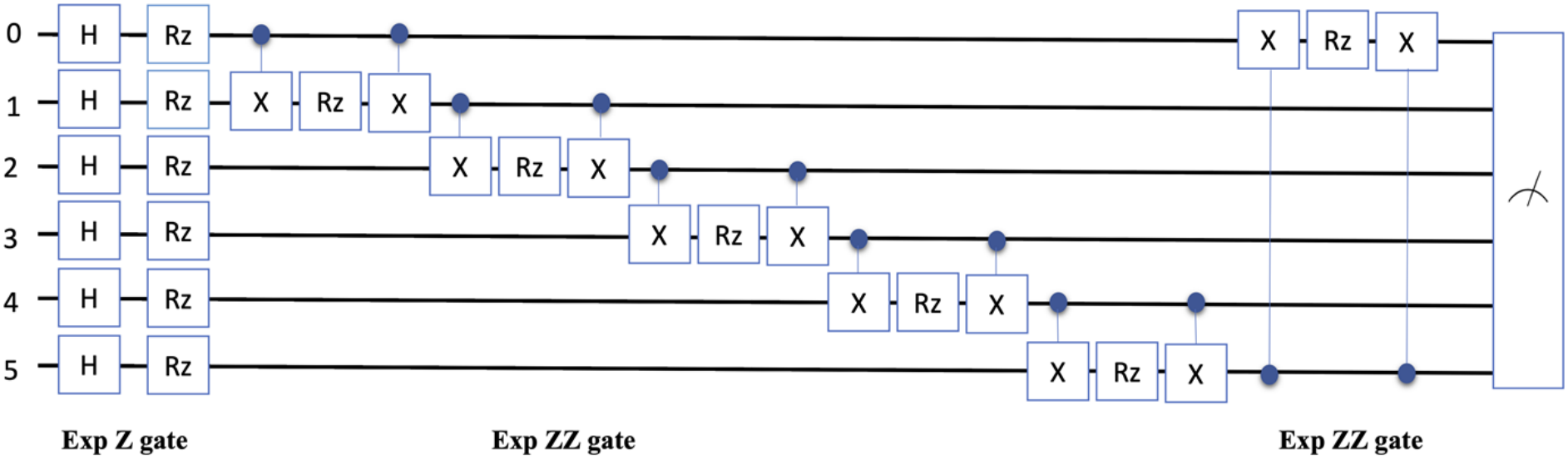
ZZ feature map quantum circuit used for neural quantum embedding (NQE).

**Figure 3.**
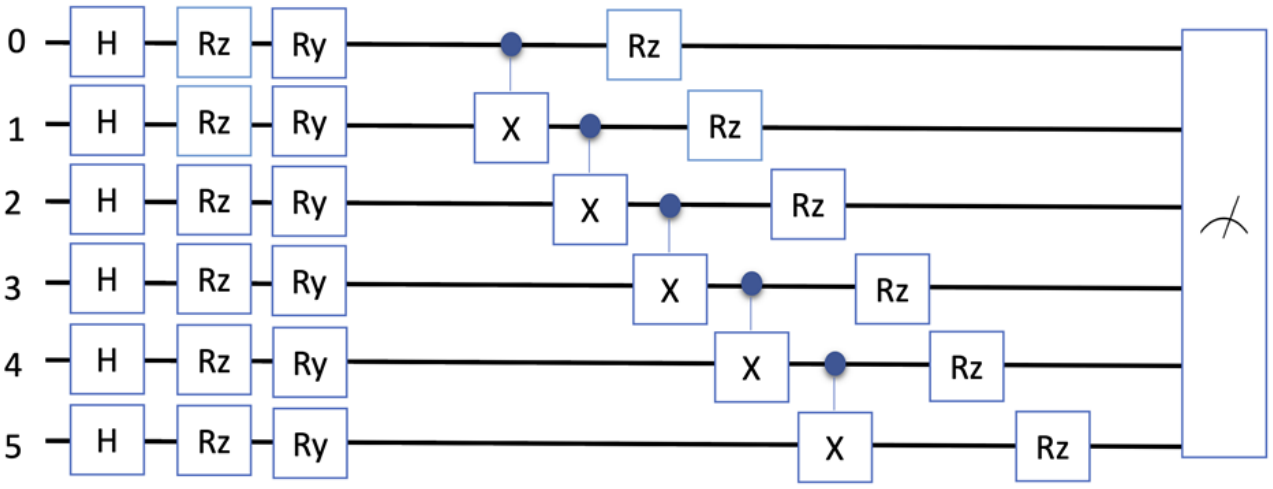
BSP feature-map circuit used for tensor-network representation and QSVC. Rotation angles are data-dependent encoding parameters set from the (NQE-transformed) input features; they are not optimized during training.

**Figure 4.**
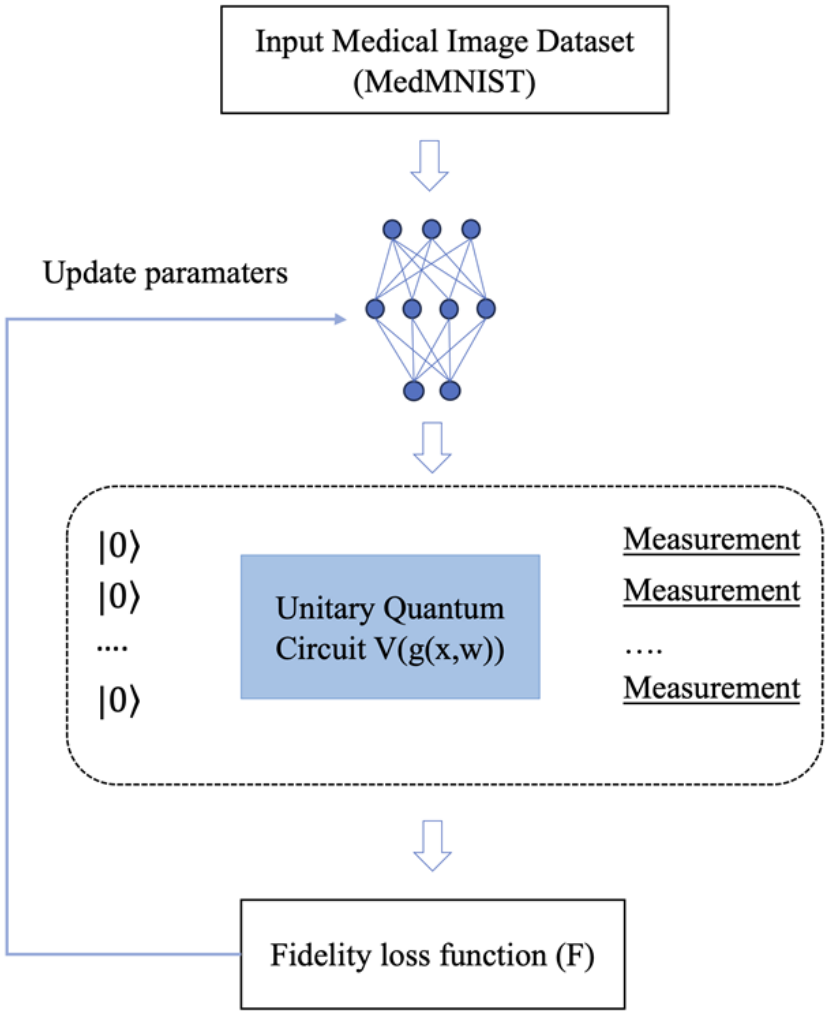
Neural Quantum Embedding (NQE) architecture. The framework integrates a classical neural network with a quantum embedding circuit to generate learned quantum feature representations for downstream classification tasks.

#### 2.2.1 ZZ Feature Map for Neural Quantum Embedding

Figure 2 shows the ZZ feature map used in the NQE component. The circuit consists of six qubits, where each qubit represents one PCA-reduced input feature. First, Hadamard gates are applied to all qubits to create superposition states. Then, single-qubit *R_z_* rotations are used to encode individual input features through phase rotations, corresponding to the exponential Z operation (Hadamard and Rz layers). After this initial encoding, entangling operations are applied between pairs of qubits using controlled-X and *R_z_* gates. These operations implement exponential ZZ-type interactions, allowing the circuit to capture correlations between different input features. The final measurement produces the quantum representation used by the NQE model.

#### 2.2.2 BSP Feature Map for Tensor-Network Simulation and QSVC

Figure 3 presents the BSP feature map employed by both the tensor network and QSVC model. Each qubit is initialized with a Hadamard gate, followed by parameterized *R_z_* and *R_y_* rotations. These rotations encode the classical features into different axes of the Bloch sphere, providing a richer quantum feature representation. The circuit then applies entangling operations between neighboring qubits using controlled-X gates and additional *R_z_* rotation gates. This structure introduces feature correlations while keeping the circuit relatively compact. The resulting quantum state is used to construct the BSP feature map, which is then applied in quantum kernel calculation, tensor-network representation, and followed by QSVC.

### 2.3 Neural Quantum Embedding (NQE) Architecture

The objective of data embedding is to transform input features into a representation that improves class separability before classification. Quantum feature maps perform this transformation by encoding classical data into quantum states through data-dependent unitary operations [18], [21]. The resulting representation can introduce nonlinear structure in Hilbert space, but its expressive power depends strongly on the encoding strategy and circuit architecture [30], [36]. Increasing circuit depth and gate count may also raise computational cost and worsen trainability or noise sensitivity [17], [33], [34].

Neural Quantum Embedding (NQE) is a hybrid classical–quantum feature-learning framework that combines a trainable classical neural network with a fixed, data-dependent quantum embedding circuit. Instead of embedding the original input features directly, the neural network first learns an optimized representation of the data. The transformed features are subsequently encoded into quantum states using a quantum feature map, allowing samples from different classes to become more distinguishable in the quantum feature space.

Given an input feature vector ***x***, a neural network parameterized by trainable weights ***w*** produces a transformed representation g(***x,w***). This representation determines the rotation angles of the quantum circuit. The diagonal phase operator of the IQP-type ZZ feature map is defined in Equation (1) [21], [40].

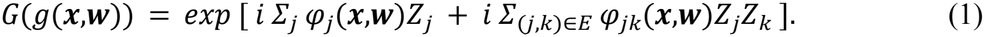

The complete *L*-layer embedding unitary is given in Equation (2), following the NQE construction [40].

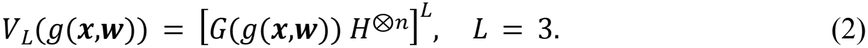

In Equation (2), *Zⱼ* denotes the Pauli-Z operator acting on qubit *j*, *ZⱼZ◻* describes the interaction between qubits *j* and *k*, *H* denotes the Hadamard operation, *G* is the diagonal phase operator in Equation (1), and *E* is the set of connected qubit pairs. The nearest-neighbour ring used in this implementation is defined in Equation (3).

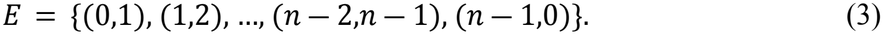

The single-qubit mapping function is defined by the neural-network output in Equation (4) [40].

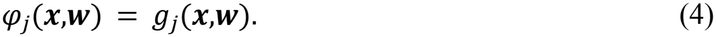

For every connected pair (*j,k*) in *E*, the two-qubit mapping function implemented in the present code is defined in Equation (5).

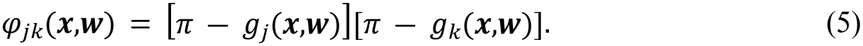

Therefore, the pairwise coefficient is not the direct product gⱼ(***x,w***)g◻(***x,w***). Instead, it is the product of the complemented neural-network outputs. The circuit applies this coefficient once to each unique ring connection; it does not include every possible pair satisfying *j ≠ k*.

Although different quantum embedding circuits can be used within the NQE framework, this study employs an Instantaneous Quantum Polynomial (IQP)-type ZZ feature map. The diagonal Pauli-Z and Pauli-ZZ phase operations commute within each encoding block. Hadamard gates are inserted between the repeated encoding blocks, and the complete feature map is repeated three times in the present implementation.

For an input sample ***xᵢ***, the learned feature vector is encoded into the n-qubit quantum state in Equation (6) [18], [40].

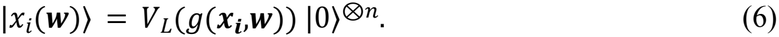

Pairs of encoded samples are compared through the quantum-state fidelity defined in Equation (7) [40].

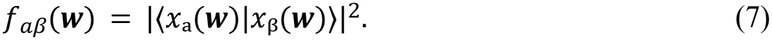

For class labels yₐ,yᵦ ∈ {−1,+1}, the original NQE fidelity loss is given in Equation (8) [40].

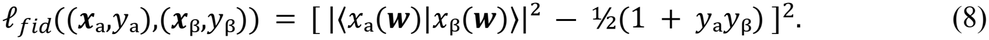

The target term ½(1 + yₐyᵦ) in Equation (8) equals one for samples from the same class and zero for samples from different classes. Consequently, minimizing the loss encourages same-class samples to have high fidelity while encouraging different-class samples to approach orthogonal quantum representations [40].

In the Python implementation, class labels are encoded as 0 and 1. Therefore, the pairwise target is constructed explicitly: tₐᵦ = 1 when yₐ = yᵦ and tₐᵦ = 0 when yₐ ≠ yᵦ. The implemented mean-squared-error loss, [*fₐᵦ*(***w***) − tₐᵦ]², is a simplified variant of the fidelity loss in Equation (8) using the label encoding described above in place of the ½(1 + *y*ₐ*y*ᵦ) target.

During training, gradients of the fidelity loss are propagated through the differentiable quantum circuit to update the neural-network parameters. The quantum embedding circuit itself does not contain separately optimized trainable quantum parameters in this implementation. The optimized neural network learns a transformation that increases inter-class distinguishability while maintaining high similarity among samples from the same class.

After convergence, the trained neural network is applied to both the training and testing datasets. The resulting transformed features are used as inputs to the subsequent quantum feature map and quantum-kernel classifier.

The complete NQE procedure consists of five stages. First, the neural network transforms the input features into a learned representation. Second, the transformed features are encoded into quantum states through the IQP-type ZZ feature map. Third, pairwise quantum fidelities are evaluated to measure the similarity between encoded samples. Fourth, the fidelity loss is minimized to optimize the neural-network parameters. Finally, the optimized transformation generates learned features for the downstream classification task.

### 2.4 Quantum Kernel-Based Classification

After learning an embedding that improves class separation, the transformed features can be utilized by machine learning classifiers. In this work, NQE is integrated with both classical SVC employing an RBF kernel and QSVC to assess the effectiveness of the learned quantum feature representations.

To reduce the computational burden associated with quantum simulation, PCA is first employed to reduce the feature dimensionality, thereby decreasing the required number of qubits. The reduced features are then processed by the NQE model to obtain optimized embeddings before classification. The QSVC classifiers are trained on BSP-encoded features, whereas the classical SVC is trained directly on the NQE-transformed features, so that NQE+SVC and NQE+BSP+QSVC share the same NQE preprocessing and allow a direct comparison of their predictive performance.

Support Vector Classification

Support Vector Classification seeks an optimal separating hyperplane by maximizing the margin between classes. The hard-margin primal SVM consists of the objective in Equation (9) and the constraint in Equation (10) [55]. Practical implementations commonly use established SVM libraries such as LIBSVM [56].

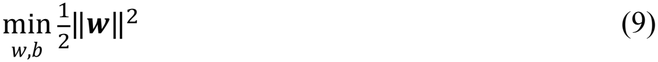

subject to

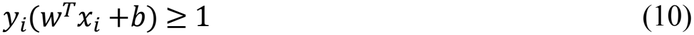

where w denotes the hyperplane normal vector, *b* is the bias term, and *y_i_* is the class label of sample *x_i_*. The corresponding dual optimization problem is obtained using Lagrange multipliers; the dual objective and constraints are given in Equations (11) and (12), respectively [55], [56].

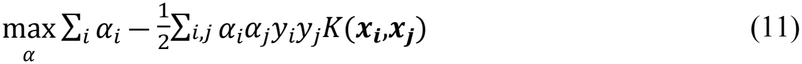

subject to

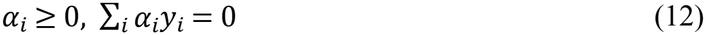

The coefficients αᵢ are the Lagrange multipliers in the dual SVM formulation. The kernel function implicitly maps data into a higher-dimensional feature space, enabling nonlinear decision boundaries; linear, polynomial, and radial-basis-function kernels are common choices [55], [56].

Quantum Support Vector Classification

QSVC extends the classical SVC framework by replacing the classical kernel with a quantum kernel derived from quantum-state overlaps. In Qiskit, the Fidelity Quantum Kernel estimates similarity between the quantum states generated from encoded input samples. This overlap-based construction follows the quantum-kernel formulation used in feature-Hilbert-space methods [18], [21].

For two feature vectors ***x*** and ***z***, the quantum kernel is defined as in Equation (13) [21].

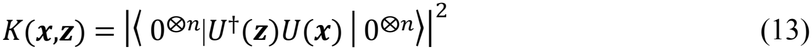

where *U*(*x*) denotes the unitary transformation composed of an initial layer of Hadamard gates followed by the quantum feature map that encodes the input data vector ***x***, while ***z*** represents another input data vector. The quantum kernel is evaluated by applying the unitary operations corresponding to the two input samples and measuring the overlap between their resulting quantum states. A larger overlap indicates that the encoded quantum states are more similar, whereas a smaller overlap suggests greater dissimilarity. The kernel value is estimated from the probability of measuring the all-zero computational basis state, |0⟩^⨂*n*^, after applying the combined operation *U*^†^(***z***)*U*(***x***). By repeating the circuit execution multiple times, the measurement frequency of the state |0⟩^⨂*n*^ provides an estimate of the quantum kernel *K*(***x***,***z***), which is subject to sampling noise.

For a fair performance comparison, the SVC and QSVC classifiers were optimized independently. The regularization parameter *C* was determined using a grid search procedure. Hyperparameter selection was based on the average F1-score obtained from three-fold cross-validation.

### 2.5 Tensor-Network-Based Quantum-Circuit Simulation and Acceleration

#### 2.5.1 Introduction to Tensor Networks

Tensor networks (TNs) provide a structured framework for representing and manipulating high-dimensional quantum states. Originally developed for quantum many-body systems, they are now widely used in quantum information and circuit simulation [43]. GPU-accelerated libraries such as NVIDIA cuTensorNet apply optimized tensor contractions and contraction-path searches to improve simulation efficiency [51].

#### 2.5.2 Tensor Representation and Tensor Contraction

Tensor networks represent high-dimensional objects as interconnected lower-order tensors. A tensor is a multidimensional array whose indices determine its order or rank [43], [45], [48]. A first-order example is the vector in Equation (14).

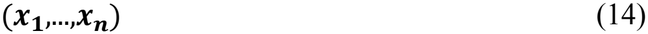

Its components are represented in index notation by Equation (15).

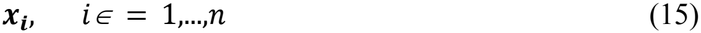

which is a first-order tensor. Similarly, a matrix ***x_i_***_,***j***_ is a second-order tensor with two indices. Higher-order tensors extend this concept by introducing additional indices to represent more complex relationships. Equations (14) and (15) establish the notation used below [43], [45].

Tensor operations are primarily performed through tensor contraction, which combines two or more tensors by summing over their shared indices. Consider two second-order tensors *a_i_*_,*j*_ and *b_j_*_,*k*_. Contracting the shared index j produces a new tensor in Equation (16) [43], [45].

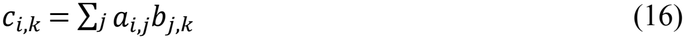

Equation (16) sums over every value of the shared index *j*; matrix multiplication is therefore a special case of tensor contraction between two second-order tensors [43], [45].

More generally, several shared indices can be contracted simultaneously, as shown in Equation (17) [43], [47].

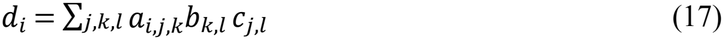

In Equation (17), the first-order tensor is obtained by contracting the third-order tensor with two second-order tensors over their shared indices.

Tensor operations are commonly illustrated using graphical notation. In this representation, an *m*-th order tensor is depicted as a node with *m* edges, where each edge corresponds to one tensor index. Tensor contraction is represented by connecting two nodes through their shared edge. As multiple tensors become interconnected through successive contractions, the resulting graph forms a tensor network. Figure 5 illustrates examples of tensor contraction between two tensors and among multiple tensors using graphical representations. Compared with conventional algebraic notation, graphical representations provide a more intuitive visualization of complex tensor operations while serving as the computational framework for tensor-network algorithms.

**Figure 5.**
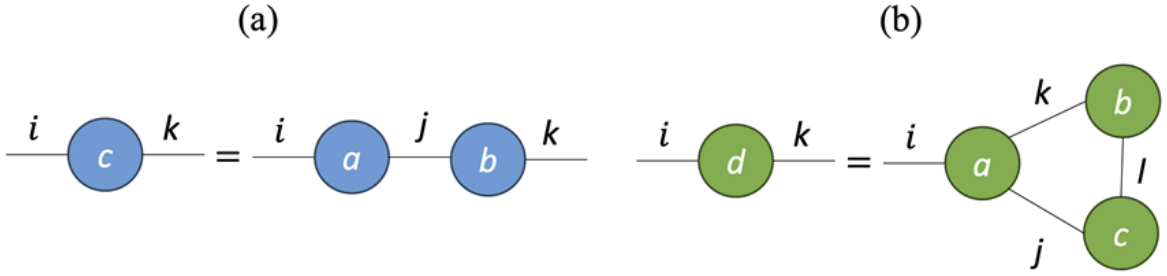
Graphical representation of tensor contraction: (a) fourth-order tensor, (b) matrix multiplication.

#### 2.5.3 Contraction-Path Optimization

Although tensor contraction is mathematically associative, the computational cost strongly depends on the order in which contractions are performed. Consequently, different contraction sequences produce the same final tensor but may require substantially different computational resources. Selecting an efficient contraction path is therefore a critical component of tensor-network algorithms.

Figure 6 illustrates this concept using a simple tensor network consisting of three tensors, *A, B,* and *C*. One possible contraction sequence first contracts tensors *A* and *B* to produce an intermediate tensor *D*, which is subsequently contracted with tensor *C* to obtain the final tensor *F*. This contraction path requires a computational cost proportional to O(n^3^).

**Figure 6.**
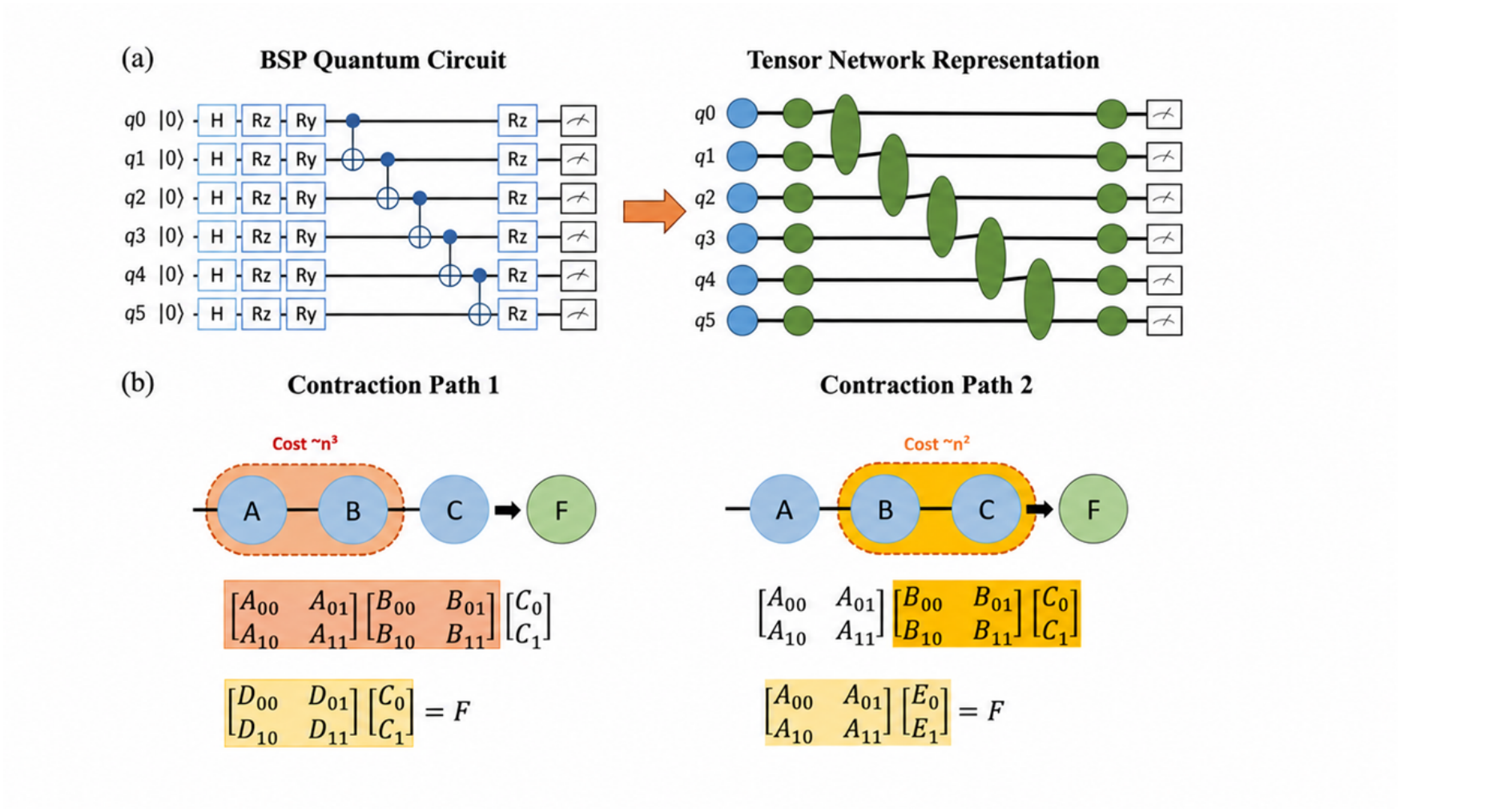
(a) Illustration of the conversion of the BSP quantum circuit into a tensor-network representation. (b) Example of tensor-network contraction path optimization. Although different contraction orders produce the same final tensor, they require different computational costs.

Alternatively, tensors *B* and *C* may be contracted first to generate an intermediate tensor *E*, followed by contraction with tensor *A*. Although this alternative sequence produces the same final tensor *F*, its computational cost is reduced to O(*n*^2^). This example demonstrates that mathematically equivalent contraction sequences can exhibit significantly different computational complexities.

#### 2.5.4 Efficient Tensor-Network Simulation Using cuTensorNet

Building upon the tensor-contraction and contraction-path optimization described above, this work employs NVIDIA cuTensorNet to simulate the QSVC circuits [51]. cuTensorNet accelerates quantum-circuit simulation on GPUs through optimized tensor contractions. Instead of materializing the complete 2^n-dimensional state vector, the circuit is converted into a tensor network, for which an efficient contraction sequence is selected. Contraction-path optimization can reduce both computational time and memory use without changing the underlying quantum state [47] [50], as illustrated in Figure 7.

**Figure 7.**
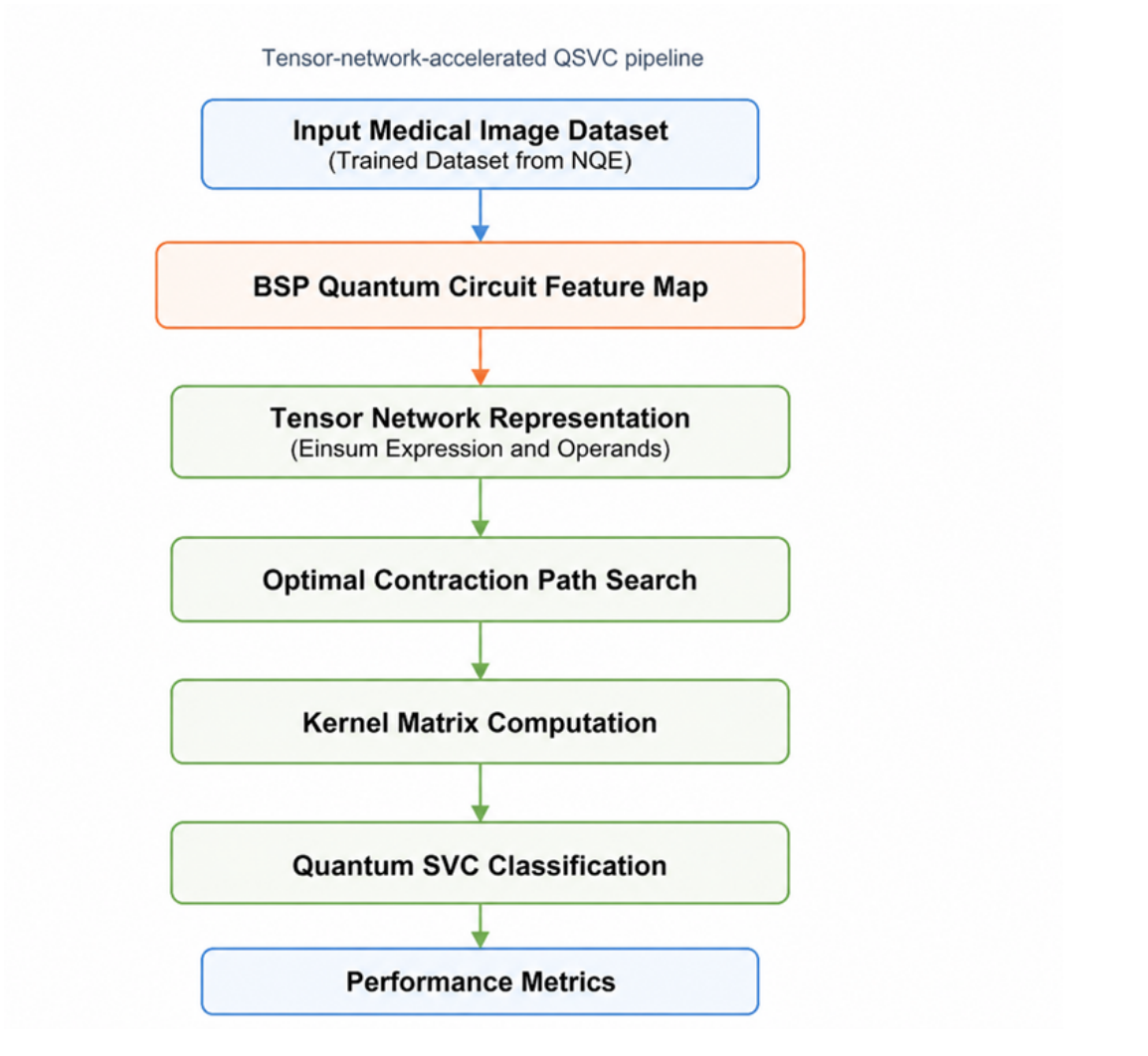
Tensor-network-accelerated QSVC workflow for medical-image classification. NQE-transformed MedMNIST data are encoded with the BSP feature map and converted into a tensor-network representation. An optimized contraction path accelerates kernel-matrix computation before QSVC classification.

QSVC simulation is particularly challenging because computational cost grows with both the number of qubits and the number of training samples [37], [38]. A full state-vector simulation requires O(*2^n^*) amplitudes for *n* qubits [19], [41], [42]. Constructing an *N*-by-*N* kernel matrix additionally requires pairwise evaluations for the training samples, leading to approximately O(*N^2^*) kernel computations. Consequently, direct simulation becomes expensive for larger quantum systems and datasets.

To address this challenge, we employ the *cuTensorNet* library together with Qiskit and cuQuantum’s *CircuitToEinsum* interface. First, Qiskit constructs the parameterized quantum kernel circuit. The *CircuitToEinsum* converter then transforms the quantum circuit into a tensor-network representation consisting of an Einstein summation expression (*einsum expression*) and its associated tensor operands. Since the circuit topology remains unchanged throughout kernel evaluation, the generated *einsum expression* only needs to be constructed once. For different pairs of input data, only the tensor operands are updated according to the encoded feature values, while the tensor-network structure is preserved. This reuse of the tensor-network representation significantly reduces the overhead associated with repeatedly constructing tensor networks.

### 2.6 Hyperparameter Optimization

To ensure a consistent comparison between the classical SVC and QSVC models, hyperparameter optimization was performed using stratified three-fold cross-validation on the training set. Because model selection and performance estimation use the same limited sample, cross-validation design can materially affect bias and stability [57], [58]. For both classifiers, the regularization parameter was evaluated at 0.1, 1, and 10, and the value with the highest mean validation F1-score was selected. For the RBF SVC, gamma remained at the scikit-learn default value of ‘scale.’ Gamma was not applicable to QSVC because the classifier received a precomputed quantum-kernel matrix. After selection, each classifier was retrained on the complete training set and evaluated on the test set.

## 3. Results

### 3.1 Experimental Setup

The experimental evaluation was conducted on four MedMNIST medical image datasets: DermaMNIST, PneumoniaMNIST, RetinaMNIST, and TissueMNIST. Each dataset was formulated as a binary classification task. The input images were resized, normalized, and flattened into feature vectors before dimensionality reduction. Principal component analysis (PCA) was applied to reduce the input feature dimension before quantum encoding. Two PCA settings were evaluated, using six and eight principal components (PCs), corresponding to six- and eight-qubit quantum circuits, respectively. The selected dimensions were constrained by the computational cost of higher-qubit quantum-kernel simulation.

Four classification frameworks were compared: (1) BSP+QSVC; (2) NQE+SVC; (3) NQE+BSP+QSVC; and (4) NQE+BSP+TN+QSVC. In the final framework, NQE-transformed features are encoded by the BSP circuit, converted to a tensor-network representation for efficient kernel computation, and classified using QSVC.

For the NQE-based methods, neural quantum embedding was used as a preprocessing and feature-embedding step before classification. The NQE model used one hidden layer, with the number of hidden nodes set to twice the number of input features. The learning rate, number of training iterations, and batch size were set to 0.01, 1000, and 10, respectively. The SGD optimizer was used for model training. Before quantum encoding, the input features were scaled to the range (0,*π*) to match the rotation-angle range of the quantum feature map. The number of qubits was determined by the number of input features after PCA.

Model performance was evaluated using 10 metrics (see Supplementary File 1 for metric definitions): true-positive rate (TPR), specificity (SPC), positive predictive value (PPV), negative predictive value (NPV), false-positive rate (FPR), false-discovery rate (FDR), false-negative rate (FNR), accuracy (ACC), F1-score, and Matthews correlation coefficient (MCC). Precision–recall-based measures are especially informative when class distributions are imbalanced [59], while MCC provides a balanced summary that incorporates all four confusion-matrix outcomes [60]. Higher values indicate better performance for TPR, SPC, PPV, NPV, ACC, F1-score, and MCC, whereas lower values are preferable for FPR, FDR, and FNR. Execution time was also recorded to assess tensor-network acceleration.

### 3.2 Classification Performance Across MedMNIST Datasets

Figure 8 illustrates classification performance across the four MedMNIST datasets using six PCs. Among the NQE-based approaches (NQE+SVC, NQE+BSP+QSVC, and NQE+BSP+TN+QSVC), at least one approach outperformed BSP+QSVC (the leftmost bar) on each of the four datasets. The only notable exception was the F1 score on TissueMNIST, where NQE+BSP+QSVC yielded a marginally lower value than BSP+QSVC (0.513 vs. 0.515). Red-colored metrics (FPR, FDR, and FNR) in Figure 8 indicate measures for which lower values denote superior performance.

**Figure 8.**
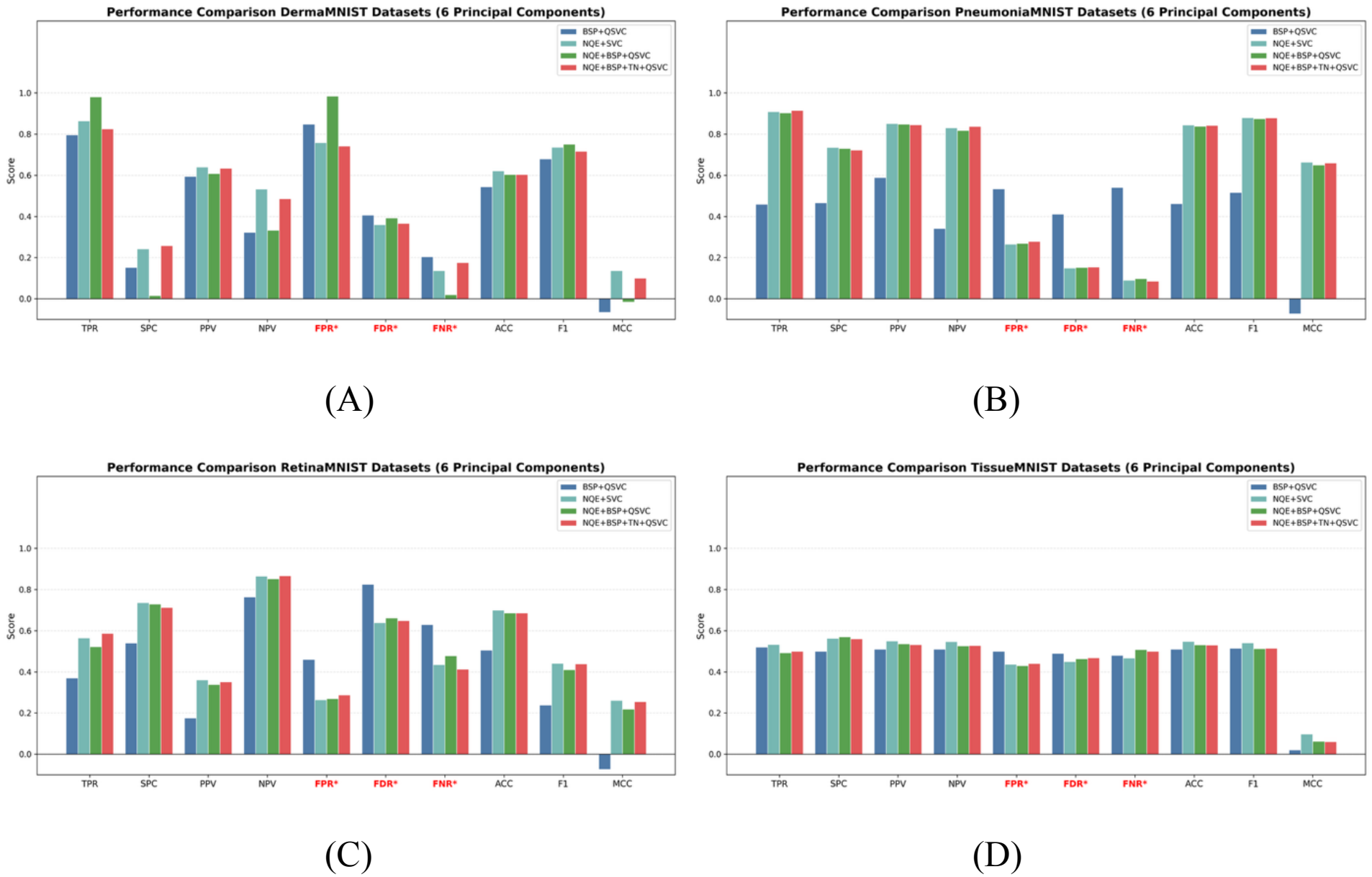
Performance comparison of four classification frameworks across four MedMNIST datasets using six PCs. BSP+QSVC, NQE+SVC, NQE+BSP+QSVC, and NQE+BSP+TN+QSVC are represented by dark blue, light blue, green, and red, respectively. (A) DermaMNIST, (B) RetinaMNIST, (C) PneumoniaMNIST, and (D) TissueMNIST.

Figure 9 illustrates performance using eight PCs. NQE-based models also outperform the BSP+QSVC framework. The only two exceptions were that BSP+QSVC achieved the highest TPR for DermaMNIST and the highest specificity (SPC) for TissueMNIST.

**Figure 9.**
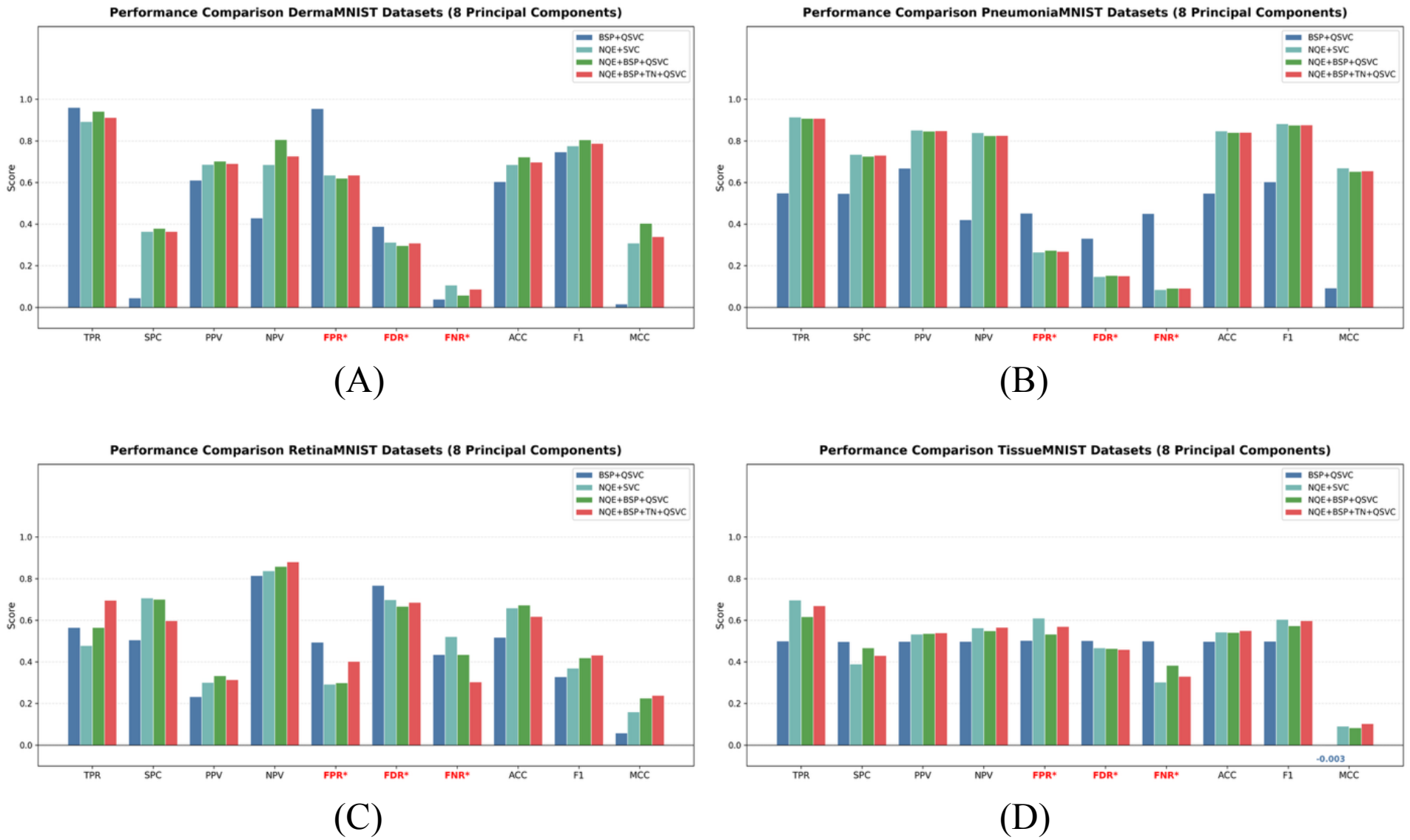
Performance comparison of four classification frameworks across four MedMNIST datasets using eight PCs. BSP+QSVC, NQE+SVC, NQE+BSP+QSVC, and NQE+BSP+TN+QSVC are represented by dark blue, light blue, green, and red, respectively. (A) DermaMNIST, (B) RetinaMNIST, (C) PneumoniaMNIST, and (D) TissueMNIST.

The F1-score combines both TPR and Precision (PPV) through their harmonic mean, providing a balanced assessment of positive-class performance. However, F1-score does not account for true negatives. The Matthews Correlation Coefficient (MCC) is generally regarded as a more balanced performance measure, particularly for imbalanced datasets [59], because it incorporates all four elements of the confusion matrix [60]. Consequently, F1-score and MCC provide more comprehensive evaluations than TPR or SPC alone.

Supplementary Tables 1A and 1B summarizes the classification performance of BSP+QSVC, NQE+SVC, NQE+BSP+QSVC, and NQE+BSP+TN+QSVC using six and eight PCs, respectively, across four MedMNIST datasets. TPR, SPC, PPV, NPV, FPR, FDR, FNR, ACC, F1-score, and MCC are presented, together with the best-metric counts and execution times.

Computational efficiency was assessed alongside classification performance for the three quantum-kernel methods. Figure 10 presents the execution times of BSP+QSVC, NQE+BSP+QSVC, and NQE+BSP+TN+QSVC with six and eight PCs (see Supplementary Tables 2A and 2B). A logarithmic scale was applied to the y-axis to accommodate the substantial differences in execution time between state-vector and tensor-network simulations. All execution times were recorded in the same Google Colab environment, which was equipped with an NVIDIA A100 Tensor Core GPU.

**Figure 10.**
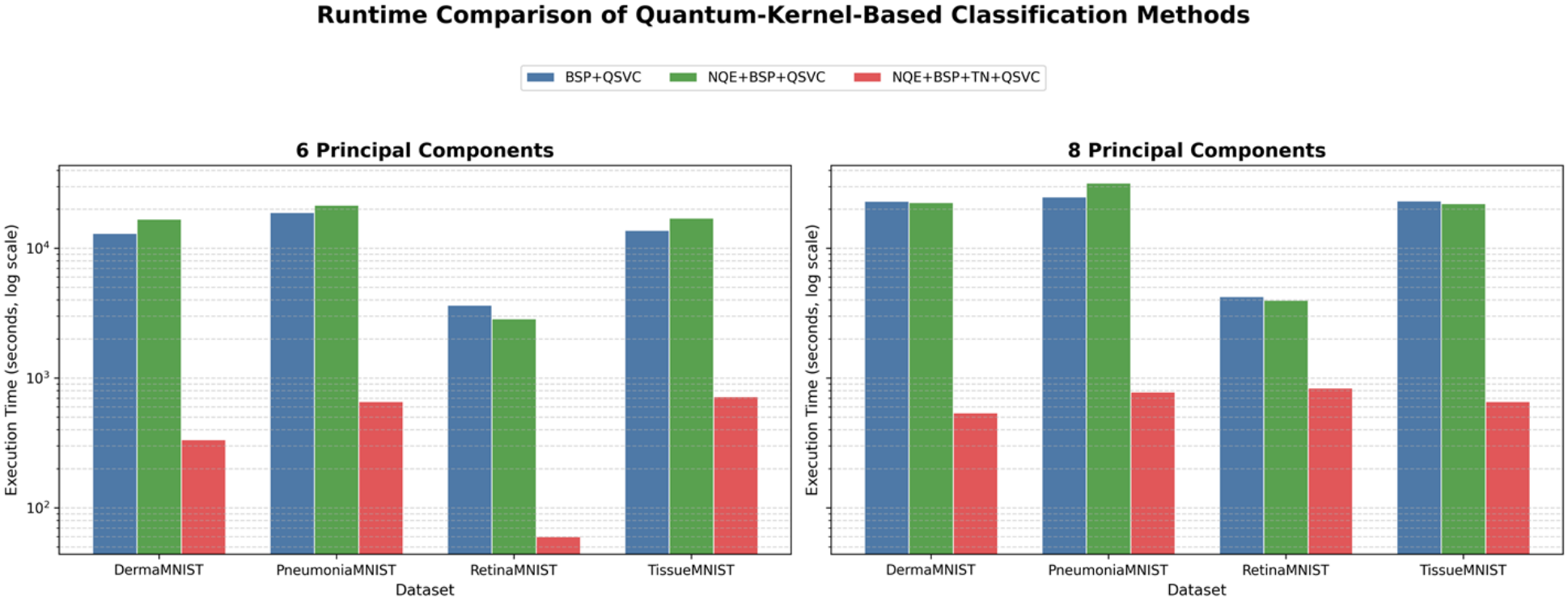
Runtime comparison of quantum-kernel classification methods using six and eight principal components.

Across all datasets and PCA settings, NQE+BSP+TN+QSVC required substantially less execution time than BSP+QSVC and NQE+BSP+QSVC. This result demonstrates that tensor-network acceleration can significantly reduce the computational cost of quantum-kernel evaluation. The runtime reduction is particularly important because QSVC-based methods require repeated quantum-kernel computations, which become increasingly expensive as the number of samples and qubits increases.

## 4. Discussion

In this section, we discuss four types of comparisons conducted in this study. First, the effectiveness of NQE was evaluated by comparing BSP+QSVC with the NQE-based frameworks. Second, the predictive performance of classical and quantum classifiers was compared using NQE+SVC as the baseline. Third, the impact of tensor-network acceleration was assessed by comparing NQE+BSP+QSVC and NQE+BSP+TN+QSVC. Finally, the influence of feature dimensionality and disease specificity was evaluated using four medical image cohorts under two feature-space settings, namely six PCs and eight PCs.

First, from Figures 8 and 9, the NQE-based frameworks consistently achieved higher accuracy, F1-score, and MCC values across all evaluated datasets.

Second, the predictive performance of NQE+SVC and NQE+BSP+TN+QSVC was compared using MCC, ACC, and F1-score, across the four medical imaging datasets. As summarized in Table 2, the six-PC experiments favored NQE+SVC in all four dataset, which achieved superior performance in most datasets according to all three metrics. However, in the eight-PC experiments, the two methods performed comparably in ACC and F1-score, while NQE+BSP+TN+QSVC achieved higher MCC values in three of the four datasets. This observation suggests that the quantum-kernel classifier may benefit more from the richer feature representation provided by the eight-PC setting, whereas the classical SVC appears more effective in the lower-dimensional six-PC setting. This hypothesis requires further experimental validation. However, due to limited computational and research resources, such investigations are left for future work.

**Table 2.**
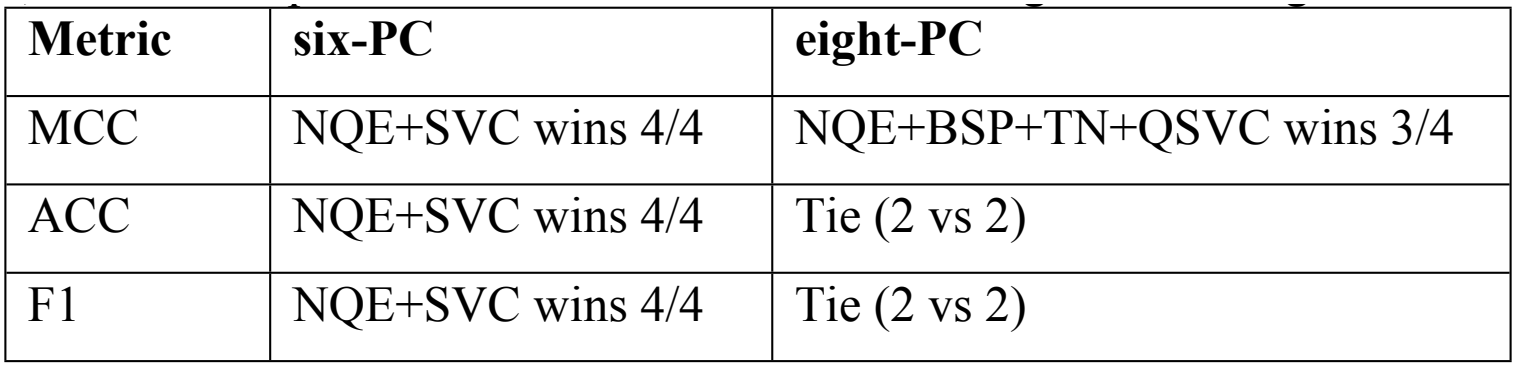
Summary of the comparative performance of NQE+SVC and NQE+BSP+TN+QSVC across four MedMNIST datasets. The number of datasets in which each method achieved superior MCC, ACC, or F1-score performance under the six-PC and eight-PC settings.

| **Metric** | **six-PC** | **eight-PC** |
|---|---|---|
| MCC | NQE+SVC wins 4/4 | NQE+BSP+TN+QSVC wins 3/4 |
| ACC | NQE+SVC wins 4/4 | Tie (2 vs 2) |
| F1 | NQE+SVC wins 4/4 | Tie (2 vs 2) |

When NQE+BSP+TN+QSVC is compared with its non-tensor-network counterpart, NQE+BSP+QSVC, neither method consistently outperforms the other. NQE+BSP+TN+QSVC attains higher MCC on three of the four datasets at both PC settings, whereas its ACC and F1-score differences vary across datasets. The largest difference, on DermaMNIST at eight PCs, favors NQE+BSP+QSVC. Since NQE+BSP+TN+QSVC and NQE+BSP+QSVC are based on the same BSP feature map and QSVC classifier, the observed differences are not expected to arise from differences in classifier architecture and may instead reflect numerical estimation. Further investigation is required to determine the precise source of these performance differences.

Third, the tensor-network implementation maintained comparable classification performance while reducing quantum-kernel computation time, demonstrating its effectiveness as a practical acceleration strategy. Since NQE+BSP+TN+QSVC and NQE+BSP+QSVC implement the same BSP-based QSVC classifier, the tensor-network component serves only as an acceleration mechanism for quantum-kernel evaluation. The remaining differences in predictive performance therefore arise from numerical estimation of the kernel matrices, rather than from differences in the underlying classification model.

Finally, using MCC as the primary performance metric, our results show that the classical NQE+SVC outperforms the NQE-based quantum classifier in MCC at six PCs on all four image datasets, so this transfer cannot be assumed.

Table 3 summarizes the MCC-based comparison between NQE+SVC and NQE+BSP+TN+QSVC across the four MedMNIST datasets using six and eight PCs. However, this trend reversed when the eight-PC setting was used, with NQE+BSP+TN+QSVC achieving higher MCC values in three of the four datasets. Notably, DermaMNIST, RetinaMNIST and TissueMNIST shifted from favoring NQE+SVC under the six-PC setting to favoring NQE+BSP+TN+QSVC under the eight-PC setting. These findings suggest that the quantum-kernel classifier may benefit more from higher-dimensional feature representations, whereas the classical SVC is more effective in lower-dimensional settings.

**Table 3.** MCC-based comparison of NQE+SVC and NQE+BSP+TN+QSVC for four MedMNIST datasets using six and eight principal components.

| **Dataset** | **6 PCs** | **8 PCs** | **Observation** |
|---|---|---|---|
| DermaMNIST | NQE+SVC (0.136) > NQE+BSP+TN+QSVC (0.100) | NQE+BSP+TN+QSVC (0.340) > NQE+SVC (0.309) | Reversal in favor of quantum model at 8 PCs |
| PneumoniaMNIST | NQE+SVC (0.664) > NQE+BSP+TN+QSVC (0.660) | NQE+SVC (0.670) > NQE+BSP+TN+QSVC (0.656) | Classical model superior for both settings |
| RetinaMNIST | NQE+SVC (0.261) > NQE+BSP+TN+QSVC (0.255) | NQE+BSP+TN+QSVC (0.239) > NQE+SVC (0.160) | Reversal in favor of quantum model at 8 PCs |
| TissueMNIST | NQE+SVC (0.097) > NQE+BSP+TN+QSVC (0.060) | NQE+BSP+TN+QSVC (0.103) > NQE+SVC (0.091) | Reversal in favor of quantum model at 8 PCs |

## 5. Conclusion

This study extends our previous work on NQE and tensor-network-accelerated quantum support vector classification to medical image analysis. Four classification frameworks, namely BSP+QSVC, NQE+SVC, NQE+BSP+QSVC, and NQE+BSP+TN+QSVC, were evaluated on four MedMNIST datasets using six- and eight-principal component representations.

The results indicate that incorporating NQE generally improved classification performance over the BSP+QSVC baseline across the evaluated datasets, with one exception. A comparison between NQE+SVC and NQE+BSP+TN+QSVC revealed that classifier performance depends on feature dimensionality. Using MCC as the primary evaluation metric, NQE+SVC achieved the highest MCC values across all four datasets under the six-PC setting. However, under the eight-PC setting, NQE+BSP+TN+QSVC achieved higher MCC values in three of the four datasets. In particular, DermaMNIST, RetinaMNIST and TissueMNIST exhibited a transition from favoring NQE+SVC at six PCs to favoring NQE+BSP+TN+QSVC at eight PCs. These observations suggest that the quantum-kernel classifier may benefit from higher-dimensional feature representations, whereas the classical SVC appears to be more effective in lower-dimensional settings. Additional studies are required to verify this hypothesis.

The tensor-network implementation substantially reduced quantum-kernel computation time, providing speed-up factors of approximately 25× to 54× compared with conventional quantum-kernel simulation. Although the measured speedups reflect both tensor-network optimization and the GPU-based execution environment, the results demonstrate that tensor-network contraction is a practical approach for accelerating large-scale quantum-kernel simulations.

Overall, the present study indicates that NQE contributes most significantly to predictive performance, whereas tensor-network methods primarily improve computational efficiency. Future work should investigate larger and more balanced datasets, multiclass classification problems, alternative quantum feature maps, and validation on real quantum hardware to further assess the potential advantages of quantum-enhanced medical image classification

## Supplementary Materials

Supplementary File 1 – Definitions of the 10 performance metrics used in the present study.

Supplementary Table 1A Classification Performance, Best Metric Counts (Best), and Execution Time (Time) Across Four MedMNIST Datasets Using Six Principal Components. Columns marked with an asterisk (*) indicate performance metrics for which lower values are preferred (FPR, FDR, and FNR).

Supplementary Table 1B Classification Performance, Best Metric Counts (Best), and Execution Time (Time) Across Four MedMNIST Datasets Using Six Principal Components. Columns marked with an asterisk (*) indicate performance metrics for which lower values are preferred (FPR, FDR, and FNR).

Supplementary Table 2A. Total Execution Time Comparison Using 6 Principal Components (PCs)

Supplementary Table 2B. Total Execution Time Comparison Using 8 Principal Components (PCs)

## Acknowledgements

Miss Aninda Astuti, Mr. Pin-Keng Shih, and Dr. Ka-Lok Ng works are supported by (i) National Science and Technology Council (NSTC), Taiwan (grant numbers: NSTC 114-2221-E-468-009), and (ii) Asia University and China Medical University Hospital (grant number: ASIA-115-CMUH-03 and ASIA-114-CMUH-07). The funding bodies were not involved in the design of the study, in the collection, analysis of the data, or in writing of the manuscript.

## References

1. Litjens, G., T. Kooi, and B.E. Bejnordi, A survey on deep learning in medical image analysis. Medical Image Analysis, 2017. 42: p. 60–88.

2. Shen, D., G. Wu, and H.I. Suk, Deep learning in medical image analysis. Annual Review of Biomedical Engineering, 2017. 19: p. 221–248.

3. Esteva, A., B. Kuprel, and R.A. Novoa, Dermatologist-level classification of skin cancer with deep neural networks. Nature, 2017. 542: p. 115–118.

4. Topol, E.J., High-performance medicine: the convergence of human and artificial intelligence. Nature Medicine, 2019. 25: p. 44–56.

5. Willemink, M.J., W.A. Koszek, and C. Hardell, Preparing medical imaging data for machine learning. Radiology, 2020. 295: p. 4–15.

6. Kumari, S. and P. Singh, Learning with less: A survey of deep learning in medical imaging under varying supervision levels. Artificial Intelligence in Medicine, 2026: p. 103375.

7. Tajbakhsh, N., J.Y. Shin, and S.R. Gurudu, Convolutional neural networks for medical image analysis: full training or fine tuning. IEEE Transactions on Medical Imaging, 2016. 35: p. 1299–1312.

8. Cheplygina, V., M. de Bruijne, and J.P.W. Pluim, Not-so-supervised: a survey of semi-supervised, multi-instance, and transfer learning in medical image analysis. Medical Image Analysis, 2019. 54: p. 280–296.

9. Xie, X., et al., A survey on incorporating domain knowledge into deep learning for medical image analysis. Medical Image Analysis, 2021. 69: p. 101985.

10. Budd, S., E.C. Robinson, and B. Kainz, A survey on active learning and human-in-the-loop deep learning for medical image analysis. Medical Image Analysis, 2021. 71: p. 102062.

11. Yang, J., R. Shi, and D. Wei, MedMNIST v2: a large-scale lightweight benchmark for 2D and 3D biomedical image classification. Scientific Data, 2023. 10: p. 41.

12. Berisha, V., et al., Digital medicine and the curse of dimensionality. NPJ Digital Medicine, 2021; 4 (1): 153.

13. Maier-Hein, L., M. Eisenmann, and A. Reinke, Why rankings of biomedical image analysis competitions should be interpreted with care. Nature Communications, 2018. 9: p. 5217.

14. Roberts, M., D. Driggs, and M. Thorpe, Common pitfalls and recommendations for using machine learning to detect and prognosticate for COVID-19 using chest radiographs and CT scans. Nature Machine Intelligence, 2021. 3: p. 199–217.

15. Shorten, C. and T.M. Khoshgoftaar, A survey on image data augmentation for deep learning. Journal of Big Data, 2019. 6: p. 60.

16. Biamonte, J., et al., Quantum machine learning. Nature, 2017. 549: p. 195–202.

17. Cerezo, M., A. Arrasmith, and R. Babbush, Variational quantum algorithms. Nature Reviews Physics, 2021. 3: p. 625–644.

18. Schuld, M. and N. Killoran, Quantum machine learning in feature Hilbert spaces. Physical review letters, 2019. 122(4): p. 040504.

19. Preskill, J., Quantum computing in the NISQ era and beyond. Quantum, 2018. 2: p. 79.

20. Huang, H.Y., R. Kueng, and J. Preskill, Information-theoretic bounds on quantum advantage in machine learning. Physical Review Letters, 2021. 126: p. 190505.

21. Havlíček, V., A.D. Córcoles, and K. Temme, Supervised learning with quantum-enhanced feature spaces. Nature, 2019. 567: p. 209–212.

22. Abbas, A., et al., The power of quantum neural networks. Nature Computational Science, 2021. 1: p. 403–409.

23. Liu, Y., S. Arunachalam, and K. Temme, A rigorous and robust quantum speed-up in supervised machine learning. Nature Physics, 2021. 17: p. 1013–1017.

24. Caro, M.C., H.Y. Huang, and M. Cerezo, Generalization in quantum machine learning from few training data. Nature Communications, 2022. 13: p. 4919.

25. Gupta, R.S., et al., A systematic review of quantum machine learning for digital health. NPJ digital medicine, 2025. 8(1): p. 237.

26. Sajjan, M., J. Li, and R. Selvarajan, Quantum machine learning for chemistry and physics. Chemical Society Reviews, 2022. 51: p. 6475–6573.

27. Niraula, D., J. Jamaluddin, and M. Matuszak, Quantum deep reinforcement learning for clinical decision support in oncology: application to adaptive radiotherapy. Scientific Reports, 2021. 11: p. 23545.

28. Geraci, J., Shattering cancer with quantum machine learning. Patterns, 2021. 2: p. 100281.

29. Kübler, J.M., S. Buchholz, and B. Schölkopf, The inductive bias of quantum kernels. Quantum, 2021. 5: p. 581.

30. Schuld, M., R. Sweke, and J.J. Meyer, Effect of data encoding on the expressive power of variational quantum-machine-learning models. Physical Review A, 2021. 103: p. 032430.

31. Hubregtsen, T., et al., Training quantum embedding kernels on near-term quantum computers. Physical Review A, 2022. 106: p. 042431.

32. Sweke, R., F. Wilde, and J.J. Meyer, Stochastic gradient descent for hybrid quantum-classical optimization. Quantum, 2020. 4: p. 314.

33. McClean, J.R., et al., Barren plateaus in quantum neural network training landscapes. Nature Communications, 2018. 9: p. 4812.

34. Wang, S., E. Fontana, and M. Cerezo, Noise-induced barren plateaus in variational quantum algorithms. Nature Communications, 2021. 12: p. 6961.

35. Larocca, M., et al., Diagnosing barren plateaus with tools from quantum optimal control. Quantum, 2022. 6: p. 824.

36. Sim, S., P.D. Johnson, and A. Aspuru-Guzik, Expressibility and entangling capability of parameterized quantum circuits for hybrid quantum-classical algorithms. Advanced Quantum Technologies, 2019. 2: p. 1900070.

37. Suzuki, T., et al., Quantum AI simulator using a hybrid CPU–FPGA approach. Sci Rep 13: 7735. 2023.

38. Thanasilp, S., et al., Exponential concentration in quantum kernel methods. Nature communications, 2024. 15(1): p. 5200.

39. Huang, H.Y., M. Broughton, and M. Mohseni, Quantum advantage in learning from experiments. Science, 2022. 376: p. 1182–1186.

40. Hur, T., I.F. Araujo, and D.K. Park, Neural quantum embedding: Pushing the limits of quantum supervised learning. arXiv, 2023. arXiv: p.2311.11412.

41. Markov, I.L. and Y. Shi, Simulating quantum computation by contracting tensor networks. SIAM Journal on Computing, 2008. 38: p. 963–981.

42. Zhou, Y., E.M. Stoudenmire, and X. Waintal, What limits the simulation of quantum computers. Physical Review X, 2020. 10: p. 041038.

43. Bridgeman, J.C. and C.T. Chubb, Hand-waving and interpretive dance: An introductory course on tensor networks. Journal of Physics A: Mathematical and Theoretical, 2017. 50: p. 223001.

44. Schollwöck, U., The density-matrix renormalization group in the age of matrix product states. Annals of Physics, 2011. 326: p. 96–192.

45. Orús, R., A practical introduction to tensor networks: matrix product states and projected entangled pair states. Annals of Physics, 2014. 349: p. 117–158.

46. Orús, R., Tensor networks for complex quantum systems. Nature Reviews Physics, 2019. 1: p. 538–550.

47. Gray, J. and S. Kourtis, Hyper-optimized tensor network contraction. Quantum, 2021. 5: p. 410.

48. Cichocki, A., et al., Tensor networks for dimensionality reduction and large-scale optimization: part 1, low-rank tensor decompositions. Foundations and Trends in Machine Learning, 2016. 9: p. 249–429.

49. Chan, G.K.L. and S. Sharma, The density matrix renormalization group in quantum chemistry. Annual Review of Physical Chemistry, 2011. 62: p. 465–481.

50. Pan, F. and P. Zhang, Simulation of quantum circuits using the big-batch tensor network method. Physical Review Letters, 2022. 128: p. 030501.

51. Nvidia, cuQuantum SDK: cuTensorNet API documentation. 2026.

52. Astuti, A., P.K. Shih, and S.C. Lee, Use of hybrid quantum-classical algorithms for enhancing biomarker classification. PLOS ONE, 2025. 20: p. e0327928.

53. Astuti, A., et al., Enhancing the performance and speed of quantum support vector classifier via neural quantum embedding and tensor network, in 2025 Second International Conference on Artificial Intelligence for Medicine, Health and Care (AIxMHC). IEEE; 2025.

54. Jolliffe, I.T. and J. Cadima, Principal component analysis: a review and recent developments. Philosophical Transactions of the Royal Society A, 2016. 374: p. 20150202.

55. Cortes, C. and V. Vapnik, Support-vector networks. Machine Learning, 1995. 20: p. 273–297.

56. Chang, C.C. and C.J. Lin, LIBSVM: a library for support vector machines. ACM Transactions on Intelligent Systems and Technology, 2011. 2: p. 27.

57. Varma, S. and R. Simon, Bias in error estimation when using cross-validation for model selection. BMC Bioinformatics, 2006. 7: p. 91.

58. Vabalas, A., et al., Machine learning algorithm validation with a limited sample size. PLOS ONE, 2019. 14: p. e0224365.

59. Saito, T. and M. Rehmsmeier, The precision–recall plot is more informative than the ROC plot when evaluating binary classifiers on imbalanced datasets. PLOS ONE, 2015. 10: p. e0118432.

60. Chicco, D. and G. Jurman, The advantages of the Matthews correlation coefficient (MCC) over F1 score and accuracy in binary classification evaluation. BMC Genomics, 2020. 21: p. 6.

